# A High-Throughput Mass Spectrometry-Based Quantification of Glucosylsphingosine from iPSC-derived macrophages

**DOI:** 10.64898/2026.12.22.776077

**Authors:** Deepti Dabral, Yuhong Fang, Lauren Spina, Yi-Han Lin, Xin Hu, Abhijeet Kapoor, Christopher A. LeClair, Yu Chen, Ellen Sidransky, Juan J. Marugan, Dingyin Tao, Mark J. Henderson

**Affiliations:** Division of Preclinical Innovation, National Center for Advancing Translational Sciences, National Institutes of Health, Rockville, Maryland, USA; Medical Genetics Branch, National Human Genome Research Institute, National Institutes of Health, Bethesda, Maryland, USA

**Author notes:** These authors contributed equally to this work (Deepti Dabral, Yuhong Fang).

**Keywords:** Glucosylsphingosine, mass spectrometry, assay development, lipid storage disease, Gaucher disease, Parkinson’s disease

## Abstract

Accurate quantification of native lipids in disease relevant biological samples is critical for understanding lipid-associated disorders and advancing therapies that restore lipid homeostasis. Glucosylsphingosine (GlcSph), a key substrate of glucocerebrosidase (GCase), is a major biomarker and pathogenic mediator of Gaucher disease (GD), a lysosomal storage disorder caused by biallelic pathogenic variants in the *GBA1* gene. Conventional methods for GlcSph quantification from cellular samples are labor-intensive and have limited throughput, restricting their application to large-scale screenings. To address this, we developed a high-throughput RapidFire mass spectrometry (RFMS) assay for direct, label-free quantification of endogenous GlcSph from macrophages derived from induced pluripotent stem cells (iPSC) homozygous for the L444P variant of *GBA1*, and its wildtype-corrected isogenic control. The RFMS assay was optimized for 384-well format, incorporating optimized cell seeding, contactless washing, and semi-automated liquid handling steps. Lipid extraction was streamlined using single-phase methanol in the presence of a d5-GlcSph internal standard for normalization and quantification. The workflow demonstrated robust performance, with a Z’ factor of >0.5 and coefficient of variation of <10%. Delivery of recombinant GCase to mutant macrophages, or treating the macrophages with the pharmacological agent ambroxol, reduced the accumulation of endogenous GlcSph, validating the utility of the assay. Leveraging this platform, we screened 45 putative small-molecule non-inhibitory chaperones of GCase for their ability to reduce GlcSph levels in *GBA1*-L444P/L444P macrophages. The result showed strong reproducibility of compound activities across experiments, establishing RFMS as an excellent tool for screening therapeutic candidates for GD.

## Introduction

Lipid storage diseases are a group of genetic metabolic disorders caused by mutations in lipid-regulating enzymes, leading to lipid accumulation in various tissues. Gaucher disease (GD) is a rare lysosomal storage disorder characterized by loss of function of the lysosomal enzyme GCase, encoded by the gene *GBA1*. Many disease-associated *GBA1* variants, for example the missense L444P variant (also known as p.L483P when including the 39 amino acid leader sequence), cause misfolding of the GCase protein, which is removed by the endoplasmic reticulum-associated degradation (ERAD) pathway, impairing the hydrolysis of glucosylceramides (GlcCer) and glucosylsphingosine (GlcSph) in the lysosome. Accumulation of lipids, particularly GlcSph, can impair lysosomal and/or mitochondrial function. More recently, it has been shown that GCase is associated with Parkinson’s disease (PD), as *GBA1* variants, including L444P, are the most frequent genetic risk factor for this and related neurodegenerative diseases (1–3). Therefore, there have been substantial efforts to develop small molecules that improve the function of GCase and restore lysosomal lipid homeostasis as a therapeutic strategy for both GD and PD.

Various assays have been developed to measure GCase enzymatic activity, many of which rely on the usage of artificial substrates, including 4-methylumbelliferyl-β-D-glucopyranoside (4-MUG) (4), 5-(Pentafluorobenzoylamino) Fluorescein Di-β-D-Glucopyranoside (PFB-FDGlu) (5), LysoFQ-GBA (6), and LysoFix-GBA (7), to provide fluorescent readouts following hydrolysis of the probe. These activity-based probes provide a proxy for GCase activity in biochemical or cell-based assays, but they do not capture the activity of the enzyme to its endogenous lipid substrates. Direct measurement of lipids in disease-relevant cells by mass spectrometry (MS) is an appealing approach that provides label-free measurement of the native substrates of GCase. Direct extraction of GlcSph and GalSph from cerebrospinal fluid, plasma and brain of chemically-induced GD primate model, and quantification using liquid chromatography-tandem mass spectrometry (LC-MS/MS) have been reported (8). Furthermore, recent implementation of RapidFire mass spectrometry (RFMS), which employs solid-phase extraction or direct injection of lipid extract, has been developed for the quantification of cholesterol and sphingosine, in a method that reduced per-sample time to under five seconds (9), greatly facilitating large-scale screening.

Two extraction methods, Bligh and Dyer and Folch, have historically been used for total lipid extraction (10, 11). These processes involve phase separation where hydrophilic biomolecules separate into the upper aqueous phase, hydrophobic biomolecules including lipids separate into the lower chloroform phase, with proteins precipitated at the inter-phase. To enable high-throughput screening, single phase lipid extraction is more desirable. Methods using butanol:methanol (3:1) (12), chloroform:methanol (1:2) (13, 14) and methanol (100%) (9, 15) could all be adapted into a high-throughput screening (HTS) workflow (9). Another consideration for the quantification of GlcSph by MS is that the signal could overlap with the isomeric GalSph, necessitating laborious chromatography approaches including supercritical fluid chromatography (16) or hydrophilic interaction liquid chromatography (HILIC) (17–19) to separate the two forms. We hypothesized that the production of a disease-relevant cell type that produces GlcSph at levels far exceeding GalSph would enable successful development of an RFMS workflow, as isomeric separation would not be required for accurate quantification of GlcSph.

GCase activity can be assessed in a broad array of cell types including fibroblasts, macrophages, neurons, glial cells, and bone cells. However not all these cell types display lipid accumulation. “Gaucher cells”, or macrophages packed with lipid, are a pathological hallmark of disease, highlighting the critical role of GCase activity in macrophages. Macrophages from healthy donors are reported to have trace amount of glucosyl- and galactosyl-sphingosine (20), and selectively blocking GCase action has been reported to cause a 10-20-fold increase in GlcSph (20). However, limited availability of donor samples harboring pathogenic GCase variants, and donor-to-donor variability, have presented obstacles in using patient-derived primary cells in pre-clinical discovery campaigns. As an alternative, iPSC-derived macrophages (21) have also been used to study GCase function and measure GlcSph accumulation, however challenges with bulk production of iPSC-derived macrophages harboring GCase mutations have impeded the establishment of high-throughput assays. The recent development of robust protocols to produce iPSC derived macrophages (22) presents an opportunity to revisit the development of a method to produce large numbers of Gaucher macrophages and to establish a high-throughput RFMS assay to quantify lipids in these cells. In order to link GlcSph accumulation to a loss of GCase function, we produced macrophages from isogenic iPSCs encoding WT/WT or L444P/L444P GCase. These cells contain exceedingly small quantities of GalSph compared to GlcSph, simplifying the development of a high-throughput RFMS assay to quantify GlcSph in these cells.

Herein, we developed and optimized an integrated semi-automated method to extract and quantify GlcSph from iPSC-derived macrophages in a high-throughput manner. A methanol-based extraction method was optimized, in conjunction with liquid handling devices, and the assay was validated using a set of GCase-modulating molecules. This method provides a robust and scalable approach to directly measure GlcSph from iPSC-derived macrophages, which will enable studies of GD, PD and other diseases associated with GCase dysfunction.

## Materials and Methods

### iPSC derived macrophage production

Induced pluripotent stem cells (iPSCs) were edited as described in Chen et al. (23). The isogenic cells were cultured and differentiated into macrophages using protocols adapted from Gutbier et al. (24). Cryopreserved iPSCs were thawed and resuspended at 2 million cells in 10 mL mTeSR Plus medium (STEMCELL Technologies; cat. no. 100-0276), supplemented with 10 µM ROCK inhibitor Y27632 (STEMCELL Technologies; cat. no. 72304). Cells were seeded onto laminin 521-coated culture dishes (Thermo Scientific; cat. no. A29249; Falcon; cat. no. 353003) and maintained with daily complete medium exchange until reaching 90% confluence. For embryoid body (EB) formation, 4 million iPSCs were suspended in mTeSR Plus containing 50 ng/mL human recombinant bone morphogenic protein-4 (hrBMP; R&D; cat. no. 314-BP-050), 20 ng/mL human stem cell factor (hrSCF; R&D; cat. no. 255-SC-050), and 50 ng/mL vascular endothelial growth factor (hrVEGF; R&D; cat. no. 293-VE-50) and transferred to AggreWell™ 800 plates (STEMCELL Technologies; cat. no. 34815). EBs were cultured for 7 days in the presence of growth factors with daily media changes. On day 7, EBs were transferred to Matrigel-coated cell culture dishes (Corning; cat. no. 354230; Greiner Bio-One; cat. no. 678104) and incubated undisturbed at 37°C, 5.5% CO₂ for 7 days. Matrigel coating was performed by diluting GFR-Matrigel (Corning cat. no. 354230) 1:30 in cold DMEM/F12 media (Gibco cat. no. 11330032) and adding a minimal volume to the culture vessel to completely cover the growth area. The vessel was incubated for 1 hour at room temperature, then used immediately or stored at 4°C before use. Cells were seeded in XVIVO-15 medium (Lonza; cat. no. BE02-053Q) supplemented with 25 ng/mL hrIL3 (Miltenyi Biotech; cat. no. 130-095-068), 100 ng/mL hrMCSF (Miltenyi Biotech; cat. no. 130-096-493), 1X penicillin/streptomycin (Gibco; cat. no. 15140122), 0.1% β-mercaptoethanol (Thermo Scientific; cat. no. 31350010), and 1% GlutaMAX (Thermo Scientific; cat. no. 35050-061). Weekly media changes were performed for 3 weeks, switching to 2 media changes per week from the 4^th^ week onwards. Pre-macrophages (premacs) released from EBs were collected and differentiated into naïve (M0) macrophages using 100 ng/mL MCSF. This was done by seeding premacs at 2 million cells per well in 2 mL XVIVO-15 medium in 6-well plates (Corning Incorporated; cat. no. 3506). On day 4, an additional 2 mL XVIVO-15 medium supplemented with 100 ng/mL MCSF was added to each well. Mature macrophages were harvested on day 8 by removal of medium, addition of 1 mL cold PBS (Gibco; cat. no. 14190-144) and incubation for 15 minutes at 4°C, followed by gentle pipetting to dislodge cells.

### Pluripotency marker assessment in iPSCs

For pluripotency marker assessment, iPSCs were cultured in dishes (Corning, Cat. no. 430167) until 90% confluent. Cells were dislodged by incubating with 2 ml accutase (Gibco, Cat. no. A1110501) at 37° C for 3 min. Cells were collected and stained with a human pluripotent stem cell analysis kit (BD Biosciences, 560461) and analyzed by flow cytometry following manufacturer’s instructions. Cells were also reseeded in a 96 well plate (Revvity PhenoPlate^TM^ 96, cat. no. 6055302) with 10 µM Y27632 rock inhibitor (Stem Cell Technologies, 72304) and incubated for 24 h, at 37 °C for immunofluorescence microscopy. The cells were stained using pluripotent stem cell immunocytochemistry kit (Thermo, A24881) according to manufacturer’s instructions and imaged using a Perkin Elmer Opera Phenix using 488 nm and 568 nm excitation lasers (Ex. 488 nm, Em. 500-550; Ex. 561 nm, Em. 570-630).

### Macrophage characterization by immunocytochemistry and flow cytometry

One million macrophages were incubated with Live/Dead™ Fixable Violet Dead Cell Stain (Invitrogen; cat. no. L34957) at 1:1000 dilution in PBS for 30 min at RT. After centrifugation at 300 x g for 5 min, supernatant was removed. Macrophages were blocked using 5 uL of Human TruStain FcX (BioLegend; cat. no. 422302) in 90 uL Cell Staining Buffer (BioLegend; cat. no. 420201) for 10 minutes at RT. For surface antibody staining, 5 uL of True-Stain Monocyte Blocker (BioLegend; cat. no. 426102) and anti-human CD14 PE (Miltenyi biotech; cat. no. 130-110-577) at 1:50 dilution was added. Samples were incubated on ice, protected from light, for 30 minutes. After washes with Cell Staining Buffer, macrophages were fixed with Fixation Buffer (BioLegend; cat. no. 420801) for 20 minutes on ice. Macrophages were washed then resuspended in 95 uL Intracellular Staining Perm Wash Buffer 10x (BioLegend; cat. no. 421002) diluted 1:10 in H2O. For intracellular antibody staining, 5 uL of True-Stain Monocyte Blocker and anti-human CD68 APC Vio777 (Miltenyi Biotech; cat. no. 130-114-654) at 1:50 dilution was added. Samples were incubated at RT, protected from light, for 20 minutes. Following washes, samples were analyzed using the Sony SH800S Cell Sorter. Analysis was done in FlowJo 11, gating for a single-cell population and for live cells. Isotype controls were as follows: REA control antibody, human IgG1, PE (Miltenyi Biotec; cat. no. 130-113-450), and REA control anti human IgG1, APC-Vio770 (Miltenyi Biotech; cat. no. 130-113-447). ArC™ amine reactive compensation bead (Thermo Fisher Scientific; A10346) and UltraComp eBeads Plus compensation beads (Invitrogen; 01-333-42) were used to compensate for the overflow of fluorescent spectra.

### GlcSph and GalSph measurement by SFC-MS in macrophages

SFC-MS quantitation was performed by the Lipidomics Shared Resource at the Medical University of South Carolina Hollings Cancer Center, as previously described (25, 26). Briefly, one million macrophages were collected by centrifugation at 300 x g for 5 minutes to remove PBS and subsequently frozen on dry ice. Total lipids were extracted from the macrophage pellets using the Bligh and Dyer method (10). The resulting organic extract was aliquoted for lipid analysis and inorganic phosphate quantitation, for input normalization. Residual PBS was removed from the pellets using nitrogen gas. Phase separation was induced by sequential addition of 3.0 mL chloroform: methanol (1:2), 0.8 mL distilled water, and 1.0 mL water, with brief vortexing after each addition. Centrifugation at 3000 x g for 5 minutes facilitated phase separation. The organic phase was collected for subsequent analysis of GlcSph, GluCer, and inorganic phosphate.

For inorganic phosphate determination, a standard curve was generated using mixtures of 0.1 mM and 1 mM NaH₂PO₄, yielding free inorganic phosphate concentrations in the range of 0–80 nmoles. An aliquot (500 µL) of lipid extract was heated at 80°C alongside inorganic phosphate standards. To dried tubes, 600 µL ashing buffer (5 M H₂SO₄, 70% HClO₄) was added, followed by overnight heating at ∼1600°C. The following day, 0.1% water, 0.9% ammonium molybdate, and 9.0% ascorbic acid were sequentially added, with brief vortexing after each addition. Samples were heated at 45°C for 30 minutes prior to measuring inorganic phosphate at 600 nm.

### RF-MS method development for glucosylsphingosine quantification

To generate a GlcSph standard curve, serial dilutions of D-glucosyl-ß1-1’-D-erythro-sphingosine (Avanti polar; Cat no. 860535P) with concentrations ranging from 50 or 25 ng/mL to 0.39ng/mL were analyzed by RFMS with or without a constant concentration of D-glucosyl-ß1-1’-D-erythro-sphingosine-d5 (d5-GlcSph) (Avanti polar; Cat no. 860636P) at 1 ng/mL, n=3 for each dilution. The MRM method used to detect and quantify GlcSph and d5-GlcSph is described in the following section. The signal for each dilution is represented by the integrated peak area, which is next used to generate the signal ratio of GlcSph to d5-GlcSph.

To compare methanol vs methyl *tert*-butyl ether (MTBE) methods for the extraction of native GlcSph, 150k macrophages pellets from WT/WT and L444P/L44P were extracted with 700 µL methanol or MTBE and analyzed by RFMS. For methanol extraction, 700 µL methanol containing 10 ng/mL d5-GlcSph was added to cells and shaken at 750 rpm at 4°C for one hour. After centrifugation at 14,000 x g for 2 min, supernatant was collected for RFMS. For MTBE extraction, methods described previously (10) were followed with 10 ng/mL d5-GlcSph added to 700 µL MTBE during extraction. After water-induced phase separation, the solution was centrifuged at 14,000 x g for 2 min, and the upper MTBE layer was transferred to a clean tube and moved to SpeedVac for solvent evaporation. The dried pellets containing lipids were resuspended with equal amount of methanol for RFMS analysis. The integrated peak area of GlcSph signal was calculated to compare the two extraction methods.

To compare glass-coated versus non-coated plates for macrophage culture, macrophages were seeded in 384-well plates (Revvity PhenoPlate^TM^ −384, 6057300) or a custom glass-coated 384-well plate (9) at 9k, 12k, 15k, 20k, 40k and 57k cells per well. The macrophages were incubated at 37°C, 5% CO2 for 72 h. At the end of the incubation, plates were imaged using phase contrast (Sartorius Incucyte). Incucyte software was used to calculate percent confluence.

### Compound and enzyme treatment of macrophages

For serial dilution compound plating, 1.4mL matrix tubes (ThermoFisher) containing individual library compounds with appropriate volume and 10mM concentration were arranged in a 96-tube rack, with column 1 empty, using an SampleStore (Azenta). Tubes of solution were stored at −20°C, then were thawed at room temperature and centrifuged briefly at 1000 rpm for 30 seconds for plating. A Janus G1 (Perkin Elmer) liquid handler 384 head with P50 pipette tips was used to transfer 12 μL of solution from 1.4mL matrix tubes into columns 3, 10 and 17 of a barcoded 384 well Low Dead Volume (LDV) acoustic source plate (Beckman 001-12782). This process was repeated until all compounds were plated in 384 LDV plates. Next a FluidX Biofill dispenser with 8 channel cassette was used to add 8 μL of DMSO to columns 4-9, 11-16 and 18-24 of all 384 LDV plates. All plates were centrifuged at 900 rpm briefly then placed on a Biomek FXp (Beckman Coulter) liquid handler. Using Beckman AP30 tips, the FXp transferred 4 μL of 10mM stock from columns 3, 10 and 17 into columns 4, 11, and 18 containing DMSO, following by mixing 3 times. This creates a 3-fold serial dilution and this process is repeated for each column to create 7 concentrations. The final plate was centrifuged and sealed using a PlateLoc (Agilent).

Compound titrations were then dispensed into 384-well plates (Revvity PhenoPlate™ 384, cat. no. 6057300) using an acoustic dispenser (Beckman Coulter Echo 650). Volumes of 60 nL and 90 nL were transferred for 72 h and 120 h treatments, respectively. Differentiated macrophages in XVIVO-15 medium were seeded at 15k cells per well in 384-well plates using a Multidrop Combi (Thermo Scientific). The final assay plate volumes were 20 µL for 72 h and 30 µL for 120 h treatments. For enzyme replacement experiment, a 7pt. titration of taliglucerase alfa was prepared, with final treatment concentrations ranging from 505 nM to 7.9 nM and incubation for 120 h. Plates were incubated at 37°C with 5% CO₂, sealed with a Breathe-Easy membrane to minimize evaporation (Sigma Aldrich cat. no. Z380059). Following incubation, phase contrast imaging (Sartorius Incucyte) was performed to assess percent confluence. Media removal was accomplished contactless by centrifugation using a BlueWasher (BlueCatBio). The GentleSpinWash uses a centrifugation, followed by a washing step, performed at the lowest dispense speed with 30 µL PBS per well, and a second centrifugation. After liquid removal, plates were subsequently frozen ‘dry’ at −20°C until further processing.

Cell viability was assessed in parallel plates using the CellTiter-Glo (CTG) One Solution Assay (Promega cat. no. G8461) at the end of the 72 h or 120 h incubation. Following compound incubation and phase contrast imaging, 25 μL of the CTG reagent was dispensed per well using a Multidrop Combi dispenser. Plates were shaken at 500 rpm for 5 minutes then centrifuged at 161 x g for 1 min. An opaque black sticker was placed across the bottom of the Phenoplate before measuring luminescence on the ViewLux equipped with clear filters.

### Liquid handling for lipid extraction

A 25 µg/mL stock solution of d5-GlcSph (Avanti Polar Lipids; cat. no. 860636) was prepared in methanol. The lipid extraction solution was generated by spiking d5-GlcSph into chilled methanol to achieve a final concentration of 10 ng/mL. Automated GlcSph extraction was performed using the Bravo Platform (Agilent Technologies, Santa Clara, CA) equipped with a 384ST head. The VWorks Automation Control Software (Agilent Technologies) was utilized to execute all extraction steps with minimal user intervention; plate sealing and unsealing, centrifugation, and shaking were conducted offline. Unfiltered tips (Agilent Technologies; cat. no. 19133-102) compatible with the 384ST head were used for dispensing methanol.

After thawing at room temperature, assay plates containing treated macrophages were placed in the orbital shaking station of the Bravo Platform. A total of 120 mL chilled methanol, spiked with d5-GlcSph (10 ng/mL or in some experiments 20 ng/mL), was added to the reservoirs of the Peltier thermal station, maintained at 4°C. Using automated software control, 70 µL of methanol from the reservoir was dispensed into each well of the 384-well plate. Plates were shaken for 1 h on a Thermo mixer set at 750 rpm and 4°C to facilitate extraction of native GlcSph. Following extraction, plates were centrifuged at 2,250 x g for 2 min and returned to the Bravo station for transfer of 45 µL methanol (containing both spiked d5-GlcSph and extracted native GlcSph) to an RFMS-compatible destination plate (Thermo Scientific; cat. no. 264573). To counteract bubble formation, the destination plate was centrifuged at 2,250 x g for 2 min prior to RapidFire MS analysis. The Bravo instrument script used for these procedures is available upon request.

### Rapid-Fire MS and MRM method

An Agilent RapidFire 365 automated solid-phase extraction system with three HPLC pumps coupled to an Agilent 6470 triple quadrupole mass spectrometer (Agilent Technologies, Santa Clara, CA) equipped with an AJS ESI interface source was used for the assay development. Agilent RapidFire 4.0 and Agilent MassHunter B.08.00 software were used for instrument control and data acquisition, respectively. Solvent A (acetonitrile/water/formic acid, 45:54.5:0.5 (v/v/v), with addition of 3 mM ammonium formate) and solvent B (acetonitrile/chloroform/formic acid, 89.5:10:0.5 (v/v/v), with addition of 3 mM ammonium formate) were used for sample loading and elution. The RapidFire blaze mode (bypass of SPE cartridge) was used for direct injection into the MS for all lipid analyses. Samples were first aspirated onto the sample collection loop (1 μL) under vacuum directly from multi-well plates. A fixed time of 400 ms was defined as the maximum aspiration time with a liquid sensor for detecting whether the loop is full (state 1). The 1 μL of sample was then directly eluted to the MS by pump 1, using 70% solvent B at a flow rate of 0.6 mL/min for 3,000 ms (state 2). The entire sampling cycle was approximately 4 s per well, finishing the analysis of a full 384-well plate in approximately 30 min. One blank injection was inserted between each well, which doubled the analysis time to about 1 h per plate. The QQQ was operated in positive mode and the gas temperature, gas flow, sheath gas temperature, and sheath gas flow were set to 325 °C, 10 L/min, 375 °C, and 11 L/min, respectively. Electrical voltages were optimized for the capillary voltage at +3500 V, nebulizer voltage at +1000 V. To achieve the best selectivity and sensitivity, the mass spectrometer was operated in multiple reaction monitoring (MRM) mode for the screening assay with details shown in Table 1.

**Table 1.** Parental ion and product ion for glucosyl sphingosine, and d5-labeled internal standards.

| **Lipid Name** | **Prec Ion** | **MS1 Res** | **Prod Ion** | **MS2 Res** | **Dwell (ms)** | **Frag (V)** | **CE (V)** | **Cell Acc (V)** | **Polarity** |
|---|---|---|---|---|---|---|---|---|---|
| **Glucosyl sphingosine** | 462.4 | wide | 282.4 | wide | 10 | 125 | 22 | 5 | Positive |
| **Glucosyl sphingosine** | 462.4 | wide | 264.5 | Unit | 10 | 125 | 18 | 5 | Positive |
| **Glucosyl sphingosine -d5** | 467.4 | wide | 287.4 | wide | 10 | 125 | 22 | 5 | Positive |
| **Glucosyl sphingosine -d5** | 467.4 | wide | 269.2 | Unit | 10 | 125 | 18 | 5 | Positive |

### Data Processing for GlcSph quantification

The acquired data from RFMS was automatically divided by well location with the corresponding data formatted and imported into Agilent MassHunter Quantitative Analysis (B.07.00) for further MRM extraction and integration analysis. For compound screening, native/d5-GlcSph was plate-wise normalized to corresponding intra-plate controls (L444P/L444P and WT, DMSO treated). An in-house software was used to fit concentration-response curves using a four-parameter Hill equation (27, 28) yielding AC50 and efficacy values. RFMS efficacy % data is plotted such that 0% corresponds to intra-plate L444P/L444P DMSO controls and −100% corresponds to intra-plate WT/WT DMSO controls. CTG efficacy % data is normalized to 0% equals intra-plate L444P/L444P DMSO controls.

### Correlation Analyses

Spearman correlation and Pearson correlation were calculated to evaluate the reproducibility of the RFMS assay. All statistical analyses were performed in GraphPad Prism.

## Results

### Production and characterization of WT and GBA1-mutant iPSC-derived macrophages

Previously, we reprogrammed an iPSC line from a patient with both PD and GD1 (*GBA1*: N370S/N370S) and reverted both *GBA1* alleles to wild-type using a CRISPR/Cas9- and piggyBac-based approach. We further used adenine base editor to convert the WT/WT line to a L444P-homozygous line. (**Figure 1a**). We then characterized the iPSCs and macrophages generated, as outlined in **Figure 1b**. First, we assessed pluripotency of the edited iPSC lines using flow cytometry and immunofluorescence microscopy. The iPSC cultures, which exhibited smooth edges and a high nucleus to cytoplasm ratio, stained negative for differentiation markers SSEA-1 (∼0%), and positive for pluripotency markers SSEA-3 (∼99%) and TRA-1-81 (∼78%). Embryoid bodies were then formed from the iPSCs (**Supplementary 1b**), which were further differentiated into macrophages using an embryoid-body path to generate myeloid lineage cells. The yield and viability of WT/WT and L444P/L444P derived macrophages were measured across weeks from three separate production runs, hereafter referred to as ‘factories’. A yield of 5-15 million (WT/WT) and 13-25 million (L444P/L444P) viable macrophages was obtained per twice-weekly harvest (**Supplementary 1c**). Viability, measured using live/dead stain, was >98%, and ∼100% for WT/WT and L444P/L444P macrophages, respectively (**Supplementary 1d**). The macrophages were positive for surface expression of CD14 and CD68 across weeks (**Supplementary 1e,f**).

**Figure 1:**
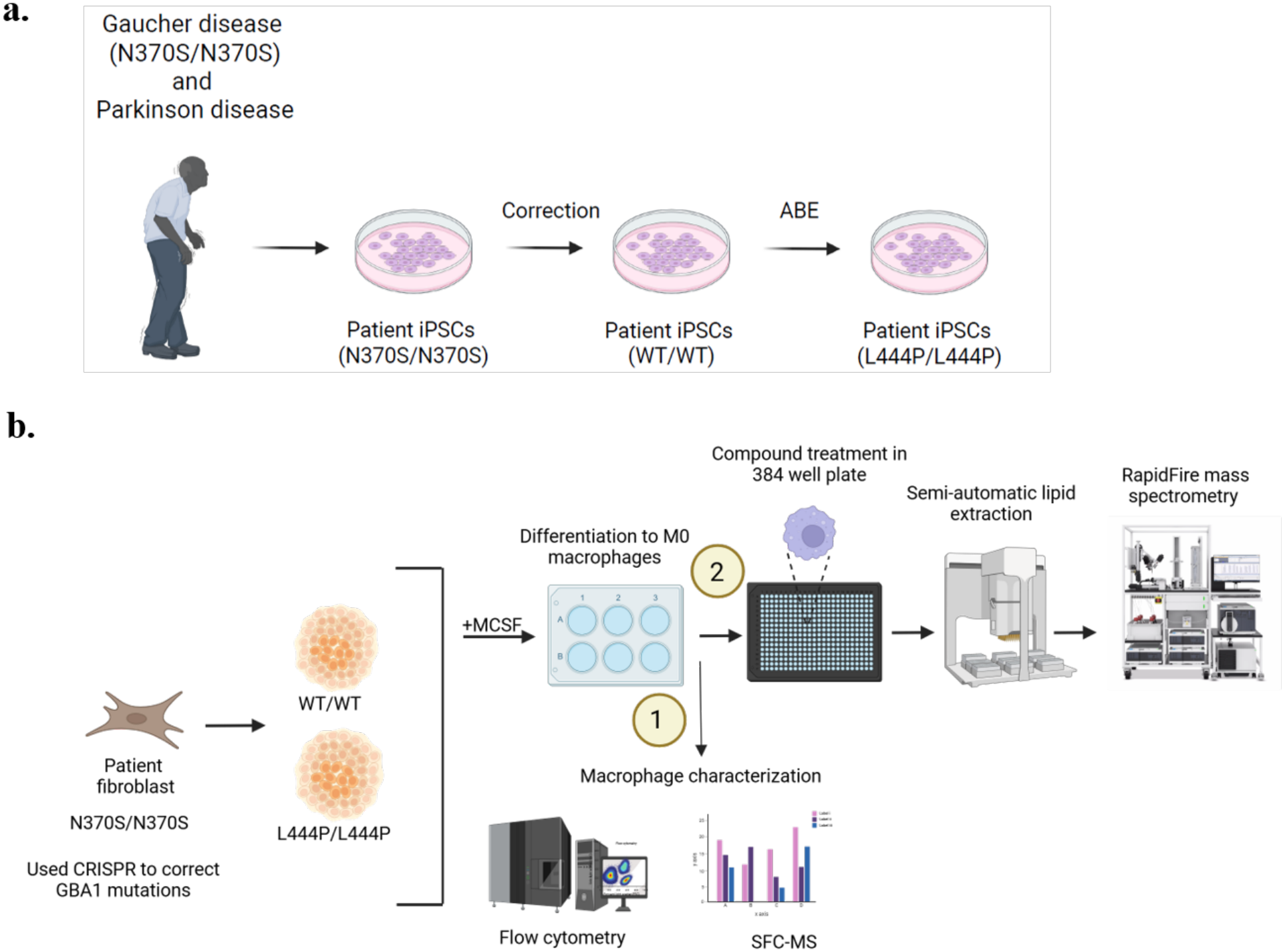
**(a)** Generation of WT/WT and L444P/L444P isogenic iPSC lines. **(b)** Schematic showing overall design of the study.

Next, we sought to measure glucosyl- and galactosylsphingosine (GlcSph and GalSph) in the iPSC-derived macrophages. Macrophages from both genotypes were pelleted and snap frozen for shipment to Medical University of South Carolina. Total lipids were extracted, and superfluid chromatography was used to separate the isomers while inorganic phosphate was measured for normalization (34, 35). The average level of GlcSph in WT/WT and L444P/L444P macrophages from four collections across weeks 5-12 were 20 picomoles and 311 picomoles, respectively (**Figure 2a**). In addition, L444P/L444P macrophages also showed an accumulation of glucosylceramides relative to WT/WT, across factories, albeit a more modest magnitude of accumulation compared to GlcSph (**Supplementary 2a, b**). In contrast, average levels of GalSph for WT/WT and L444P/L444P macrophages across weeks were 0.1 picomoles and 0.08 picomoles, respectively (**Figure 2b**). This indicates ∼200-fold excess GlcSph compared to GalSph in the WT/WT, and ∼3882-fold in L444P/L444P macrophages. The GlcSph difference between L444P/L444P and WT/WT averaged ∼20-fold across weeks (**Supplementary 3a**), while GalSph levels were similar between genotypes (**Supplementary 3b**). These findings were consistent across factories (**Supplementary 4a, b**). The genotype-specific GlcSph accumulation, in conjunction with relatively low levels of GalSph, indicated that macrophages were suitable for the development of a RFMS based HTS assay, as separation of the isomers would not be required due to negligible levels of GalSph.

**Figure 2:**
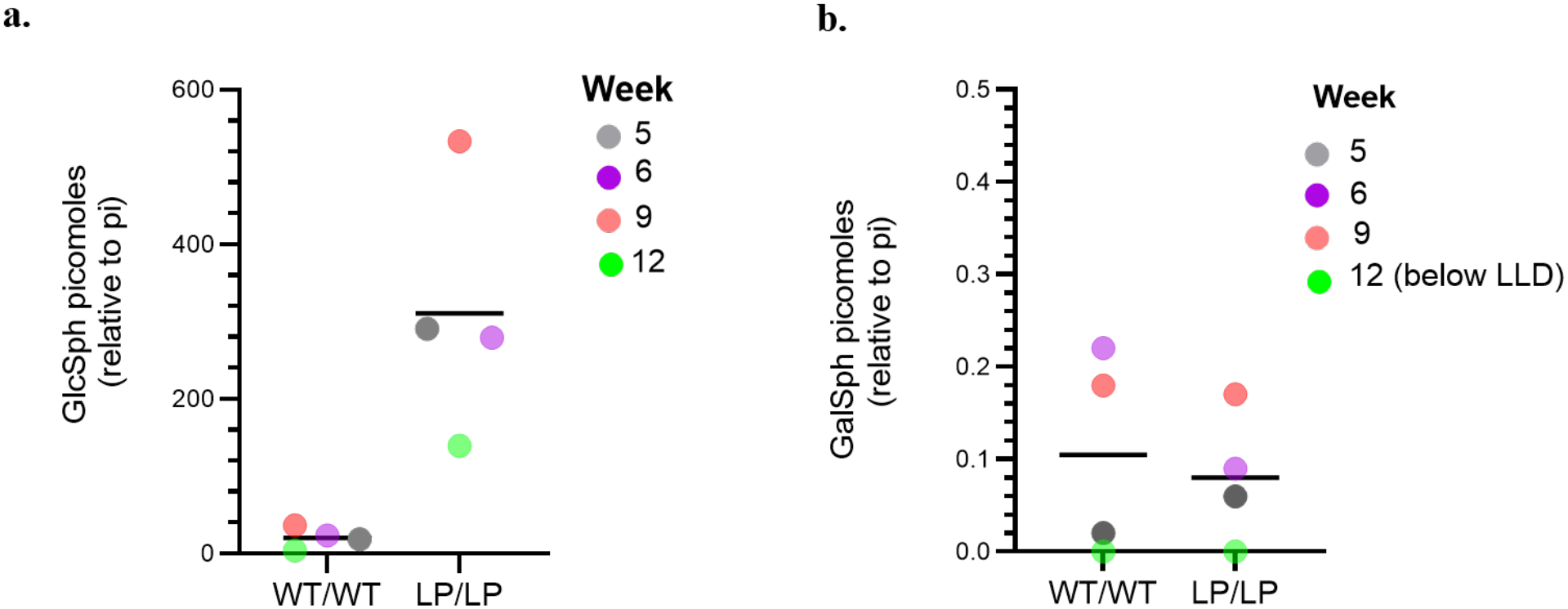
Glucosylsphingosine (GlcSph) and galactosylsphingosine (GalSph) levels measured by SFC-MS in iPSC derived WT/WT and L444P/L444P macrophages harvested from cell factories across weeks. (a) GlcSph and (b) GalSph were quantified by SFC-MS and results were normalized to inorganic phosphate (pi) quantitation (mean, n=4).

### RF-MS method development for glucosylsphingosine quantification

To determine the linearity and sensitivity of measuring GlcSph by RFMS, a serial dilution of GlcSph ranging from 50 or 25 ng/mL to 0.39 ng/mL was generated, with or without a constant concentration of d5-GlcSph at 1 ng/mL, and injected to RFMS. Importantly, inclusion of d5-GlcSph did not alter the native GlcSph signal or linearity at any concentrations tested (**Figure 3a, b**). The integrated area from the GlcSph signal at varying concentrations showed linearity across replicates, and the lowest concentration of GlcSph that could be confidently quantified was 0.39 ng/mL. The ratiometric quantitation of GlcSph, normalized to d5-GlcSph, showed a linear curve with R² of 0.99 across the concentration range (**Figure 3c**).

**Figure 3:**
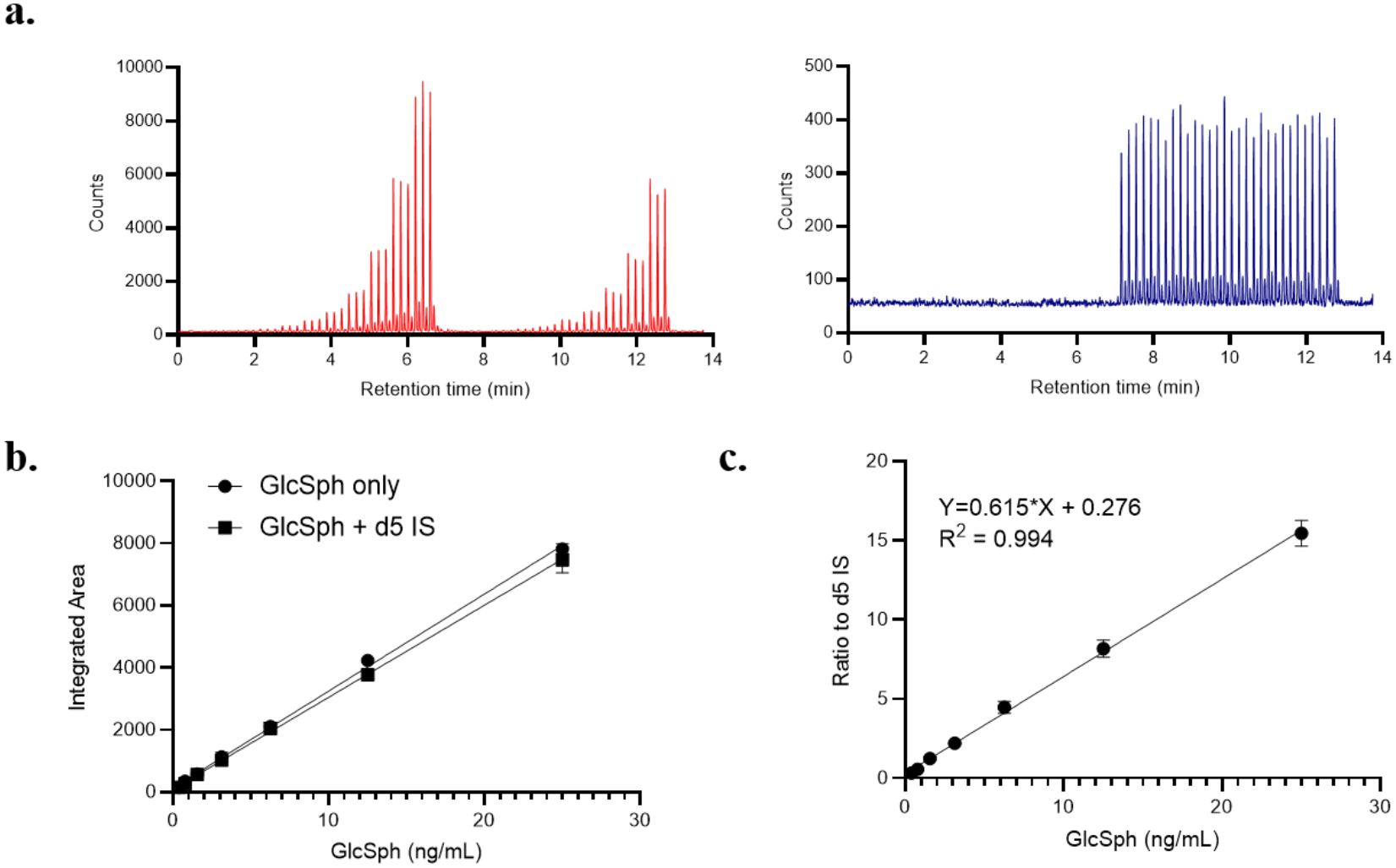
RFMS method development for GlcSph quantification. **(a)** Serial dilutions of GlcSph (red trace) with concentrations ranging from 50 or 25 ng/mL to 0.39 ng/mL (n=3) were analyzed by RFMS with or without a constant concentration of d5-GlcSph at 1 ng/mL (blue trace). **(b)** Signal of GlcSph for each dilution is represented by the integrated peak area. **(c)** Data presented as ratio to the signal of d5-GlcSph. Data is mean ± SEM; n=3 for each dilution of GlcSph.

Next, we focused on establishing culture conditions that would support optimal viability of the macrophages in 384-well plates. We tested standard and glass coated plates at varying macrophage densities, based on our prior observation that glass coating was beneficial when a harsh lipid extraction solvent, such as MTBE, was used (9). We observed slightly better macrophage growth in the standard plates compared to glass-coated plates for both genotypes at seeding densities over 9k per well (**Figure 4a, b**). We then sought to identify a solvent for GlcSph extraction from macrophages that is suitable to establish a semi-automated workflow using a liquid handling device. 150k macrophages were extracted in methanol or MTBE and analyzed by RFMS (**Figure 4c**). The integrated area of GlcSph extracted from WT/WT macrophages was around 200 for both extraction solvents (**Figure 4c**), while that from L444P/L444P macrophages was around 1,900 by MTBE and over 2,800 by methanol (**Figure 4c**), possibly due to a better solubility of GlcSph in methanol. The superior performance of the methanol-only extraction approach, in conjunction with optimal cell growth in standard plates, led us to combine these conditions for subsequent experiments.

**Figure 4:**
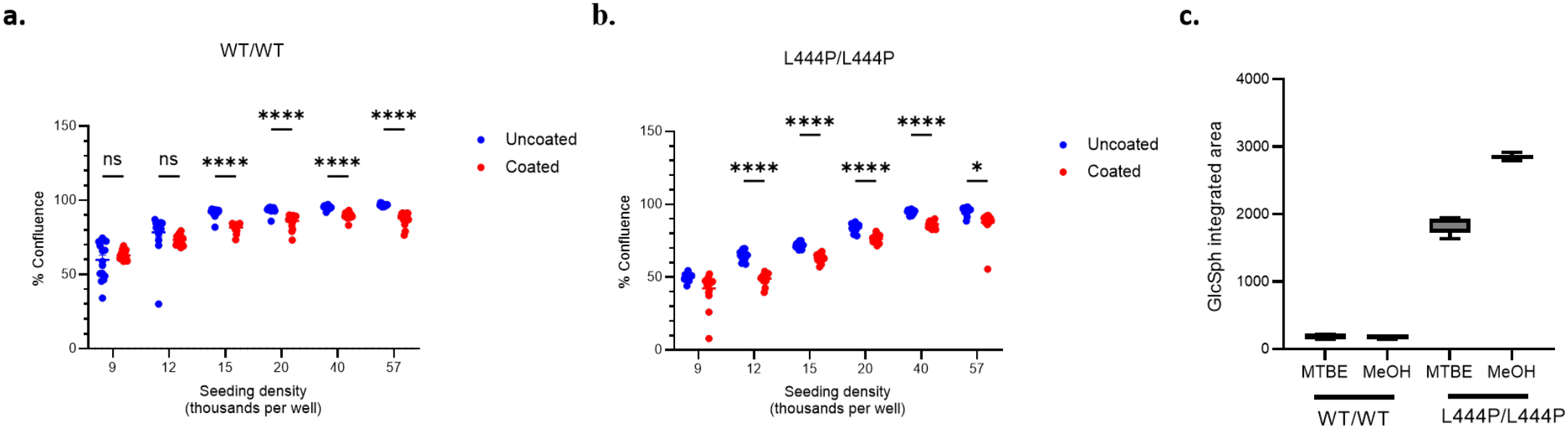
RFMS method optimization for quantification of native GlcSph from macrophages. **(a)** Macrophage growth in uncoated and glass coated 384w plate expressed as percent confluence. Data is mean ± SEM; n=16. **(b)** 150,000 iPSC derived WT/WT and L444P/L44P macrophages were extracted with 700 µL MTBE or methanol and analyzed by RFMS. Signal of GlcSph represented by the integrated peak area is plotted. Data is mean ± SEM; n=5. * p<0.05, **** p<0.0001.

### Optimization of a RFMS assay for high-throughput screening

To evaluate the reliability of the RFMS-based assay for an HTS implementation, we examined the Z’ factor, coefficient of variation (% CV), and signal window (fold-change) of GlcSph quantification for L444P/L444P versus WT/WT macrophages seeded at 9k, 12k, 15k, 20k, 40k, and 57k cells per well in a 384-well plate. After seeding for 72h, lipids were extracted by methanol using a Bravo liquid handing system, followed by RFMS analysis. As expected, the GlcSph signal was higher in L444P/L444P cells compared to WT cells, which were at the lower limit of detection at all cell densities (**Figure 5a**). The Z’ factor, which serves as a dimensionless statistical value used in HTS to measure the quality, robustness, and statistical power of a cell-based or biochemical assay (29), was used to determine the optimal seeding density. An excellent Z’ factor (>0.5) was achieved at all seeding densities except 9k cells per well (**Figure 5b**), while a % CV of less than 10% was observed in L444P/L444P cells tested at all densities except 57k cells per well (**Figure 5c**). The signal window for GlcSph accumulation in L444P/L444P macrophages, relative to WT/WT, ranged from 5- to 16-fold (**Figure 5d**). The variation in fold-change is attributed to detection-limits for GlcSph in WT/WT macrophages at low cell numbers, as GlcSph remained below the lower limit of detection. Importantly, seeding at 15k cells per well yielded the best assay performance, evidenced by a Z’ factor of 0.72, % CV 5.6, and a signal window of 8.4 (**Figure 5b-d**).

**Figure 5:**
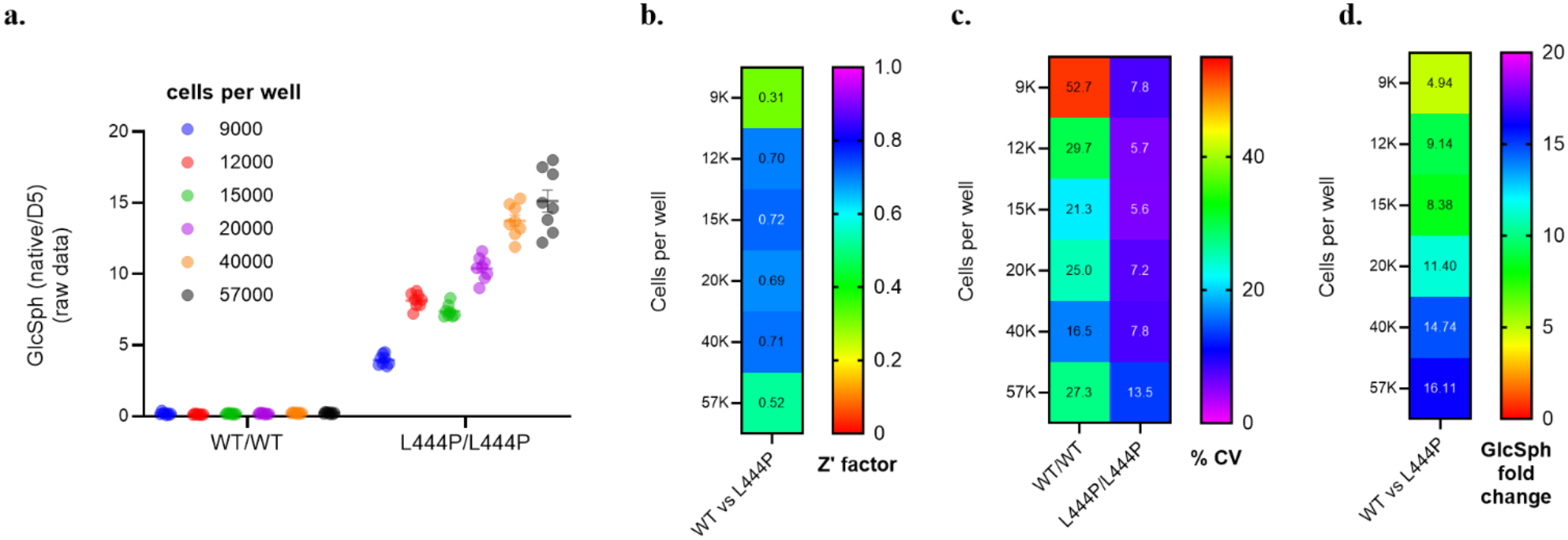
Assessing the performance of the RFMS assay to measure GlcSph. **(a)** GlcSph native/d5 ratio at varying cells per well of WT/WT and L444P/L444P macrophages. **(b-d)** Assay statistics for GlcSph levels in L444P vs WT iPSC macrophages with lipid extraction performed 72h post-plating into 384-well plates. **(b)** Z’ factor **(c)** % CV, and **(d)** fold change measured at varying cells per well.

Next, we evaluated assay performance after longer incubation time, which is more appropriate for studying the effect of small molecule chaperones of GCase. Several GCase chaperones including ambroxol, LTI-291, and GT-02287 have reached human clinical trials for both GD and PD (30–32). Based on the mode of action, this class of compounds could take several days to confer maximal effect on lipid homeostasis (21, 33–35). Therefore, we examined assay metrics at 72 h and 120 h after seeding cells on a 384-well plate, to identify time-dependent changes in GlcSph levels. Considering the earlier observation that 15k cells per well showed favorable performance at 72 h, and performance decreased at high cell densities, macrophages were seeded at 3k, 6k, 9k, 12k, 15k, or 20k per well and incubated for 72 h or 120 h prior to GlcSph extraction. At 72 h, the ratio of GlcSph in L444P/L444P macrophages relative to WT/WT was 1.7 (3k), 6.6 (6k), 11.7 (9k), 16.6 (12k), 19.9 (15k), and 24.7 (20k) (**Figure 6a**). The longer incubation to 120 h showed similar results with ratios of 1.6 (3k), 6.2 (6k), 10.0 (9k), 16.0 (12k), 18.0 (15k), and 23.9 (20k), indicating signal robustness even after extended culture time (**Figure 6b**). Again, 15k cells per well showed the most favorable performance, with a Z’ factor 0.8 at 72 h and 0.5 at 120 h, and % CV values of 5% and 14%, respectively (**Figure 6 a, b**). Therefore, 15k cells per well was selected for subsequent assays.

**Figure 6:**
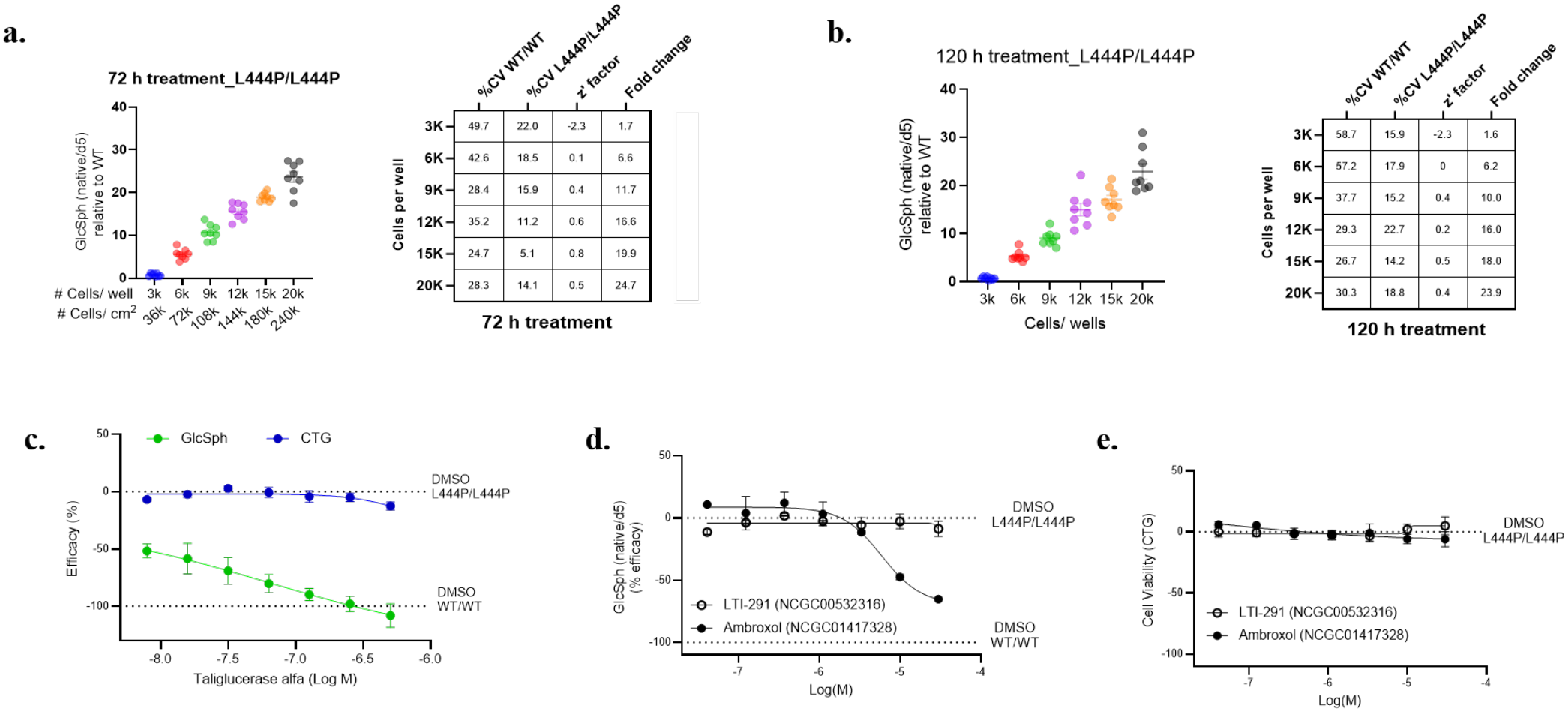
RFMS based HTS optimization for treatment duration of 72 h vs 120 h. Z’ factor, % CV and GluSph fold change in L444P/L444P macrophages at **(a)** 72 h treatment. **(b)** 120 h treatment. Data is mean ± SEM; n=8. **(c)** Taliglucerase alfa (Elylyso, recombinant GCase) treatment shows dose-dependent reduction of native GlcSph in L444P/L444P macrophages (mean ± SD; n= 4). Viability was measured using a CellTiterGlo assay (mean ± SD; n= 4). **(d)** RFMS Dose-response curves of ambroxol (filled circle) and LTI-291 (open circle). Native GlcSph / d5-GlcSph ratio was normalized to WT (−100%) and L444P/L444P vehicle treated (0%) intraplate controls (mean ± SD, n=3). Corresponding viability data (CTG, mean ± SD, n=3) is shown in **(e)** normalized to vehicle treated (0%) and zero ATP signal (−100%). Experiments in panels c-e were performed using macrophages seeded at 15k cells per well in 384w plates, 120 h treatment, d5-GlcSph at 20 ng/mL.

We next assessed the capacity to detect a reversal of GlcSph accumulation in L444P/L444P macrophages treated with recombinant glucocerebrosidase or pharmacological chaperone molecules. Taliglucerase alfa (Elelyso) has been used as an enzyme replacement therapy for GD. The enzyme is taken up by cells through endocytosis and transported to the lysosome, where it catalyzes the hydrolysis of accumulated GlcSph, thereby correcting the underlying metabolic defect (36). Treating the L444P/L444P macrophages with taliglucerase alfa at concentrations ranging from 505 nM to 8 nM for 120 h resulted in a dose-dependent decrease in GlcSph back to WT levels, as detected by RFMS assay (**Figure 6c**). The tested concentrations did not induce cytotoxicity, as shown by the CellTiterGlo (CTG) assay used for measuring cell viability. For pharmacological chaperones of GCase, ambroxol and LTI-291 were tested. Ambroxol is reported to be a pharmacological chaperone of GCase that increases its lysosomal trafficking and activity and has been shown to improve enzyme function in peripheral blood derived macrophages collected from patients with GD (32, 37–42). LTI-291 is an allosteric activator of GCase (31) that was evaluated in a Phase 2 clinical trial for PD (NCT05819359) but was discontinued in June 2026 after it failed to slow disease progression. Both compounds were tested as 7-point titrations ranging from 30 to 0.04 µM for 120 h in L444P/L444P macrophages. The resulting dose-response curves showed reduced GlcSph accumulation in L444P/L444P macrophages treated with ambroxol, while LTI-291 appeared inactive (**Figure 6d**). Neither compound showed toxicity, as measured by the CTG assay (**Figure 6e**).

### Implementation of the workflow to characterize novel GCase modulators

After confirming that taliglucerase alfa and the small molecule GCase modulator ambroxol showed detectable reduction in native GlcSph in L444P/L444P macrophages, we pursued a HTS of a compound collection. Our prior discovery efforts led to two non-inhibitory GCase chaperones chemotypes, NCGC758 (43, 44) and NCGC607 (45). Medicinal chemistry efforts yielded structural analogs of each of the compounds, and we predicted the RFMS assay would enable characterization of a structure-activity relationship. The L444P/L444P macrophages were seeded at 15k cells per well in 384-well plates and treated with 45 non-inhibitory GCase chaperone analogs including lead compounds NCGC758 and NCGC607 at 7-point titration (1:3; 30 µM – 0.04 µM) for 120 h.

Following measurement of GlcSph in the RFMS assay, 43 out of the 45 compounds were ranked by efficacy (**Figure 7a**). Two compounds were omitted because NCGC00263117 showed high toxicity across doses (**Supplementary Figure 5a**) and NCGC00241602 appeared to have the same MRM transition as the d5-GlcSph, which yielded in an inaccurate native/d5-GluSph ratio (**Supplementary Figure 5b**). No other toxicity was observed except NCGC00242315 and NCGC00242316, at the highest dose (**Supplementary Figure 5c**). In addition, 17 out of the 43 compounds, including ambroxol, showed greater than 50% efficacy in reducing GlcSph levels (**Figure 7a**).

**Figure 7:**
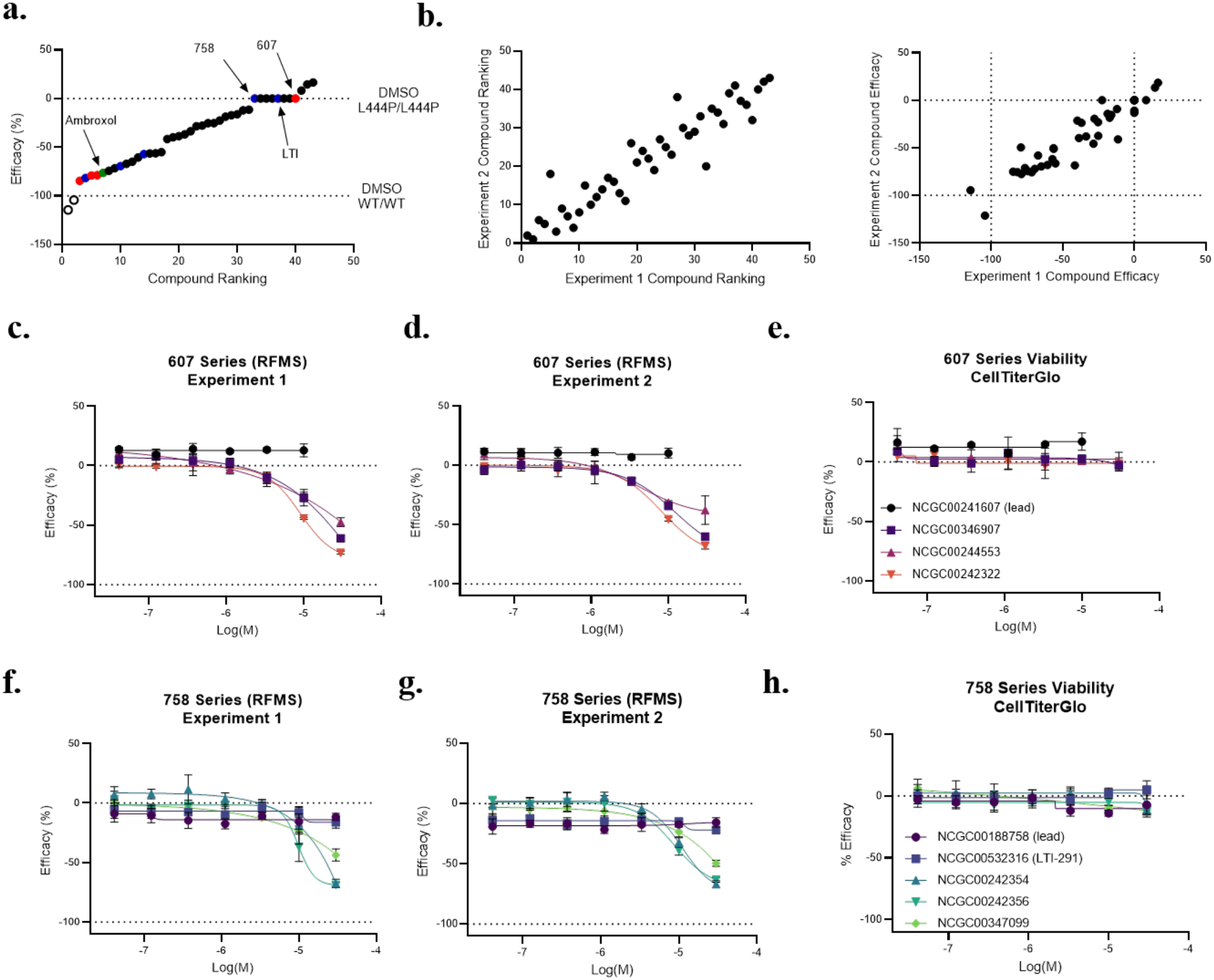
RFMS based screening of chaperone analogs from series NCGC607 and NCGC758. **(a)** Compound ranking by efficacy for reducing native GlcSph in L444P/L444P macrophages. 43 out of 45 compounds plotted. Selected compounds from the 607 series are highlighted in red. Selected compounds of the 758 series are highlighted in blue. The selected compounds for these series have dose response curves shown in c-h. Ambroxol is highlighted in green. The open circles note compounds that showed toxicity at top dose. **(b)** The assay was highly reproducible across experiments. Comparing efficacy ranking (Spearman r = 0.94, p < 0.0001) or efficacy values (Pearson R squared = 0.89, p < 0.0001) across two independent harvests and platings of iPSC macrophages. Each independent experiment includes n=3 per treatment condition. **(c-d)** Dose-response curves of selected 607 series compounds from GlcSph quantification by RFMS. RFMS data from Experiment 1 (n=3) is plotted in **(c)** and data from Experiment 2 (n=3) is plotted in **(d)**. Corresponding viability data (CTG, n=3) is plotted in **(e)**. **(f-g)** Dose-response curves for selected 758 series compounds with GlcSph quantification by RFMS. RFMS data from Experiment 1 (n=3) is plotted in **(f)** and data from Experiment 2 (n=3) is plotted in **(g)**. Corresponding viability data (CTG, n=3) is plotted in **(h)**. Experiments were performed using macrophages seeded at 15k cells per well in 384-well plates, 120 h treatment, d5-GlcSph at 20 ng/mL.

We found that the assay was highly reproducible across independent experiments (**Figure 7b**). A Spearman’s rank-order correlation was performed to determine the relationship between compound ranking by efficacy for two independent experiments. There was a strong positive correlation between the two, which was statistically significant, *r*_s_(41) = 0.94, p < 0.0001. Similarly, a Pearson’s correlation coefficient was calculated to assess the relationship between the efficacy values across the two experiments. There was a strong, positive correlation, *r*(41) = 0.94, p < 0.0001. The coefficient of determination was R^2^ = 0.89.

The experiments identified analogs in the NCGC607 and NCGC758 series that reduced native GlcSph accumulation in L444P/L444P macrophages to a greater extent than the original hits, which were inactive under the experimental conditions (**Figure 7c-h, Supplementary Figure 6**). Several compounds, including NCGC00242322 (607-series) and NCGC00242356 (758-series) showed notable capacity to reduce GlcSph. The results suggest that the assay is a promising tool for identifying small molecule GCase modulators that restore native GlcSph levels in the cellular context.

## Discussion

Robust assays to measure GCase activity within a cellular environment are important to guide the discovery and development of small molecules that improve lysosomal function of the enzyme. Previously, evaluating GCase in the cellular context involved immunocytochemistry-based visualization of GCase trafficking or measuring GCase enzymatic activity through fluorogenic probes (6, 7, 38, 46). We pursued direct quantification of a GCase native substrate, GlcSph, rather than utilizing artificial substrates that interact with the enzyme in unique ways. GlcSph accumulation is not only a biomarker of GCase dysfunction but is hypothesized to play a pathogenic role in *GBA1*-associated PD itself (47–52). Here, we developed an integrated semi-automated HTS workflow that directly quantifies GlcSph in iPSC-derived macrophages in a high-throughput manner, facilitating drug discovery for GD and PD. A primary challenge of the RFMS-based method lies in producing disease-relevant cells at a scale sufficient for HTS. Using a recently reported protocol, we generated large numbers of iPSC-derived *GBA1*-L444P/L444P macrophages that enabled the screening of a compound library containing over 40 candidate GCase modulators. With the typical yield of cell production from a factory, we could comfortably test 48 compounds per week in triplicate, preparing separate plates for the GlcSph (RFMS) and viability (CTG) readouts. Because macrophage production and harvests could be sustained over six weeks, we anticipate the assay is well suited for testing hundreds of compounds per factory, with potential to expand capacity by establishing and maintaining more macrophage factories.

Lipid extraction from cells using MTBE followed by RFMS detection has been previously described for cholesterol and sphingosine quantification in an HTS setting (9). MTBE has also been shown to extract GlcSph from iPSC-derived neuronal progenitor cells from patients with GD (53). We tested our previously optimized MTBE workflow for GlcSph extraction to compare with the one-pot methanol extraction, and the result showed that the GlcSph signal was higher from methanol extraction than from the MTBE extraction. MTBE extraction of GluSph could be further optimized by increasing the shaking time from previously established 7 minutes to 1 hour, but the favorable signal obtained from simplified methanol extraction, which also minimized liquid transfers, led us to select it for GlcSph quantification. For all extraction methods, d5-GlcSph was added to serve as an internal standard and used for signal normalization. During the development of the method, we observed a decrease in d5-GlcSph signal as the reagent was stored for prolonged periods at −80C. To circumvent loss in assay performance that might arise from decreased signal of the d5-GlcSph, the IS concentration was increased from 10 ng/mL to 20 ng/mL. We found the exact concentration of d5-GlcSph to be a less important contributor to assay performance than maintaining a signal above the detection threshold within a given experiment.

The second challenge in developing a high-throughput MS-based method for quantifying GlcSph is the interference caused by GalSph, as both isomers share similar mass-to-charge ratios and MRM transitions. Consequently, effective method development requires upstream chromatographic separation of these species, which limits high-throughput capabilities. In GD macrophages, GlcSph levels increase due to deficient or non-functional GCase (21). In the iPSC macrophages produced in our studies, GlcSph levels were ∼20-fold higher in L444P/L444P compared to WT/WT cells, while GalSph remained equivalent in both genotypes. These results demonstrate that the isogenic iPSC-derived macrophage model accurately recapitulates GD lipid dysfunction, exhibiting selective accumulation of GlcSph and GlcCer, but not GalSph. Importantly, in this model, GalSph levels were exceedingly low where impact on GlcSph measurements was determined to be negligible, thus allowing RFMS-based quantification of GlcSph without separation of the isomers.

There are several limitations to consider with the reported assay. As the desired readout for GlcSph is a loss-of-signal, perturbations that reduce cell viability would likely show up as false-positives in the assay. To address this possibility, we monitored confluence and cell viability, by microscopy and CellTiterGlo assays, respectively, to ensure that reductions in GlcSph were not due to variable cell seeding or increased cell death. Similarly, close examination of the native GlcSph and d5-GlcSph signals is a critical step in interpreting the RFMS data. Although rare, we identified one compound that appeared to have the same MRM as the IS, which resulted in an artificially low native/IS ratio. If needed, one could identify artifacts in the assay by processing plates where the compound is added to cells and immediately processed for GlcSph in the RFMS assay, as any activity at time zero could be attributed to assay interference. Another limitation is that findings encountered in iPSC-derived macrophages might not translate to other cell types, including neurons or glial cells, that are implicated in GCase-associated neurodegenerative disorders.

The RFMS method’s ability to detect compound-induced reduction in GlcSph was first evaluated using recombinant GCase (taliglucerase alfa), and two GCase modulators, ambroxol and LTI-291/BIA 28-6156. Taliglucerase alfa effectively reduced GlcSph levels in L444P/L444P macrophages, as measured by the RFMS assay, to WT/WT levels. Ambroxol showed a dose-dependent reduction in GlcSph levels, whereas LTI-291/BIA 28-6156 showed minimal efficacy under these conditions. Ambroxol has been evaluated in a phase II clinical trial for PD dementia, where it increased GCase activity levels in white blood cells, although its effects on cognition remain unclear (54). Additional clinical trials are evaluating ambroxol’s ability to modify PD (ASPro-PD trial, NCT05778617), *GBA1*-associated PD (AMBITIOUS trial, NCT05287503) (55), and mild dementia with Lewy bodies (ANeED trial, NCT04588285). LTI-291/BIA 28-6156 shares structural similarity with NCGC758 (pyrazolopyrimidine). The clinical trial evaluating LTI-291/BIA 28-6156’s effect on *GBA1*-PD was discontinued as it did not meet its primary endpoint or slow disease progression (NCT05819359). While GCase is a compelling target for PD based on genetic evidence, most early clinical trial readouts have demonstrated no-to-modest improvements for patients treated with GCase modulators, highlighting the need to identify more efficacious small molecules. More recently, GAIN therapeutics disclosed Phase 1 results for rexaceract, a positive allosteric modulator (PAM) and pharmacological chaperone of GCase that reportedly reduced GlcSph in PD patients dosed for 90 days and is now progressing to Phase 2 (NCT07280299).

We evaluated the potential of the RFMS assay to enable high-throughput structure-activity-relationship studies for the identification of GCase modulators. We evaluated analogs of previously identified non-inhibitory pharmacological chaperones, NCGC607 and NCGC758, across multiple rounds of screening. Several NCGC607 and NCGC758 series analogs showed consistent dose-dependent decreases in GlcSph in L444P/L444P macrophages. Importantly, while the assay can report on functional activity of GCase, other cellular mechanisms could also converge upon changes in GlcSph levels, for instance perturbations of lipid synthesis. Therefore, orthogonal assays to measure GCase binding are required to support mechanistic insight and demonstrate on-target activity.

Our studies indicate the RFMS-based method to measure GlcSph from iPSC-macrophages is robust, reproducible, and suitable for detecting compounds capable of altering GCase function. We anticipate that similar RFMS-based methods can be developed to measure lipid accumulation in other lysosomal storage diseases, including GalSph (Krabbe), sphingomyelin (Niemann-Pick), and gangliosides (Tay-Sachs, Sandhoff), when coupled with production of disease-relevant cells.

## Acknowledgement

We gratefully acknowledge the Lipidomics Shared Resource at the Hollings Cancer Center, Medical University of South Carolina, for measuring GlcCer and GlcSph by SFC-MS. We also thank the Compound Management team, including Kelli Wilson and Hsiu-ling Lin at the National Center for Advancing Translational Sciences (NCATS) for maintaining and plating compounds. The authors thank Ravi Jagasia and Roche for valuable discussions about direct measurement of GlcSph and for training on the methods they developed to produce iPSC-derived macrophages. YC, JM, ES, and MH thank the SPARK NS Translational Research Program for their support. DD thanks the NIH Intramural Research Programs for a post-doctoral fellowship at NCATS. This research was supported in part by the Intramural Research Programs of the National Center for Advancing Translational Sciences (NCATS) and the National Human Genome Research Institute (NHGRI), NIH. The contribution of the NIH authors was made as part of their official duties as NIH federal employees, follow agency policy requirements, and are considered Works of the United States Government. However, the findings and conclusions presented in this paper are those of the authors and do not necessarily reflect the views of the NIH of the U.S. Department of Health and Human Services.

## Authors contribution

DD and LS carried out iPSC culture, macrophage production, marker assessment using flow cytometry and microscopy and performed assay development experiments. LS carried out the taliglucerase alfa and 607/758 analog experiments. YF and YL developed the RFMS protocol and GlcSph extraction method. DD, YL, YF and LS extracted GlcSph using semi-automatic method. TD and YF acquired and analyzed RFMS data. DD, LS, YL, AK, XH and MH analyzed HTS data and designed experiments. DD drafted the original manuscript. LS, YL, DT, and MH provided substantial writing and editing to the manuscript. ES, YC, JM, DT, and MH conceived the approach. All authors contributed to editing and review of the manuscript.

