## Supplementary Figs 1-6 for "A High-Throughput Mass Spectrometry-Based Quantification of Glucosylsphingosine from iPSC-derived macrophages"

### SUPPLEMENTARY FIGURES

#### Supplementary Figure 1

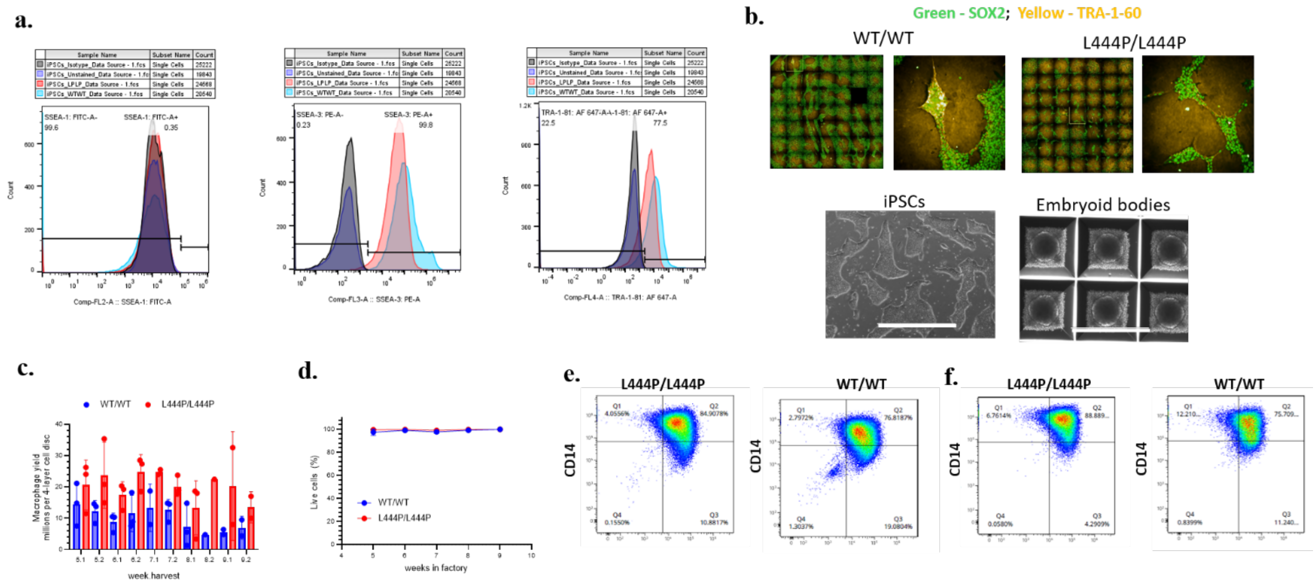



**Supplementary Figure 1: Characterization of iPSC-derived macrophages. (a)** L444P/L444P and isogenic WT control iPSCs stain positive for pluripotency markers SSEA-3 and TRA-1-81 and negative for differentiation marker SSEA-1. **(b)** iPSCs stain positive for pluripotency markers SOX2 (green) and TRA-1-60 (yellow) and formed intermediate embryonic bodies, visualized by phase contrast microscopy. Scale bars = 1 micron. **(c)** Average macrophage yields were 10-20 million viable cells per harvest for both L444P/L444P and WT genotypes. **(d)** Macrophages were >95% viable at harvest, measured using live/dead staining. **(e-f)** Macrophages expressed CD14 and CD68 for both genotypes. Flow cytometry data from week 8 harvest 1 (e) and week 11 harvest 2 (f), which are nearby harvests for Experiment 1 and Experiment 2 in Figure 7.

### Supplementary Figure 2

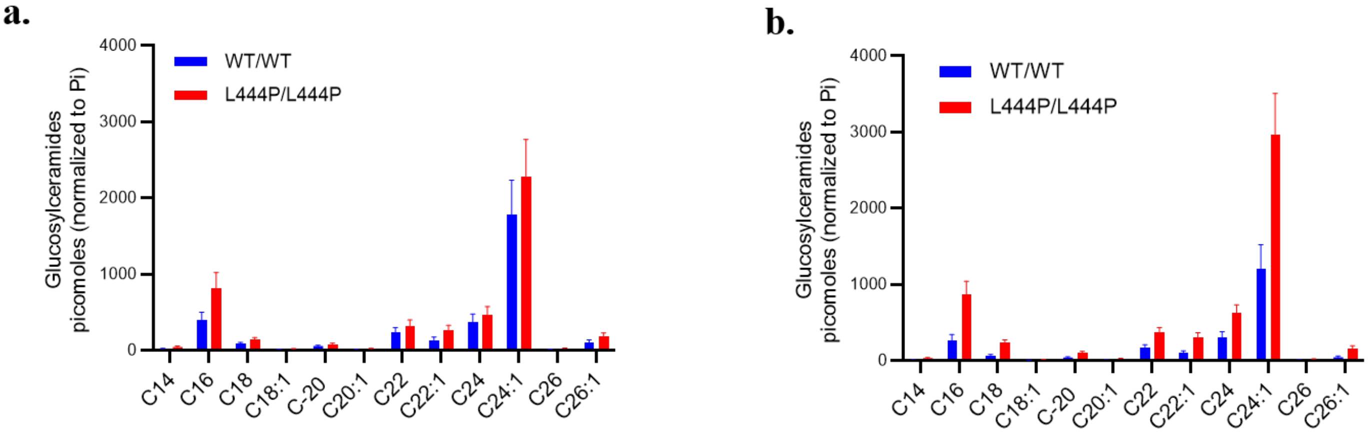


**Supplementary Figure 2: Measurement of ceramide species from iPSC-derived macrophages.** The levels of glucosylceramides containing various fatty-acyl chains were measured in L444P/L444P and WT/WT macrophages by SFC-MS. Ceramides were measured across two independently established factories, and data was normalized to inorganic phosphate. Ceramide levels from **(a)** factory #1 and **(b)** factory #2.

### Supplementary Figure 3

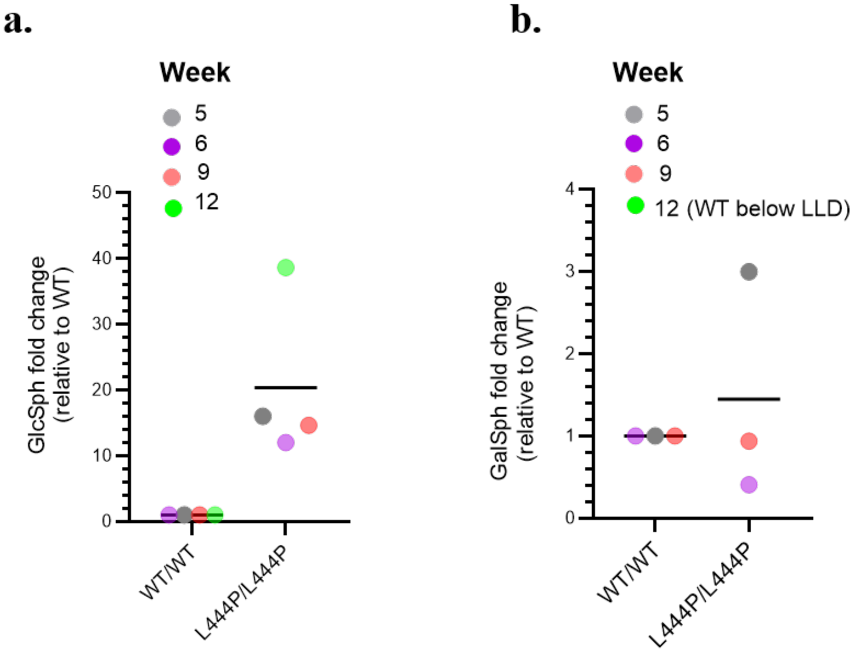


**Supplementary Figure 3: Abundance of the isomeric glucosylsphingosine (GlcSph) and galactosylsphingosine (GalSph) in iPSC-derived macrophages.** The relative levels of **(a)** GlcSph and **(b)** GalSph were assessed in iPSC derived macrophages collected across weeks, from factory #1. The isomers were separated and quantified by SFC-MS and levels are normalized to WT/WT, on a per-week basis.

### Supplementary Figure 4

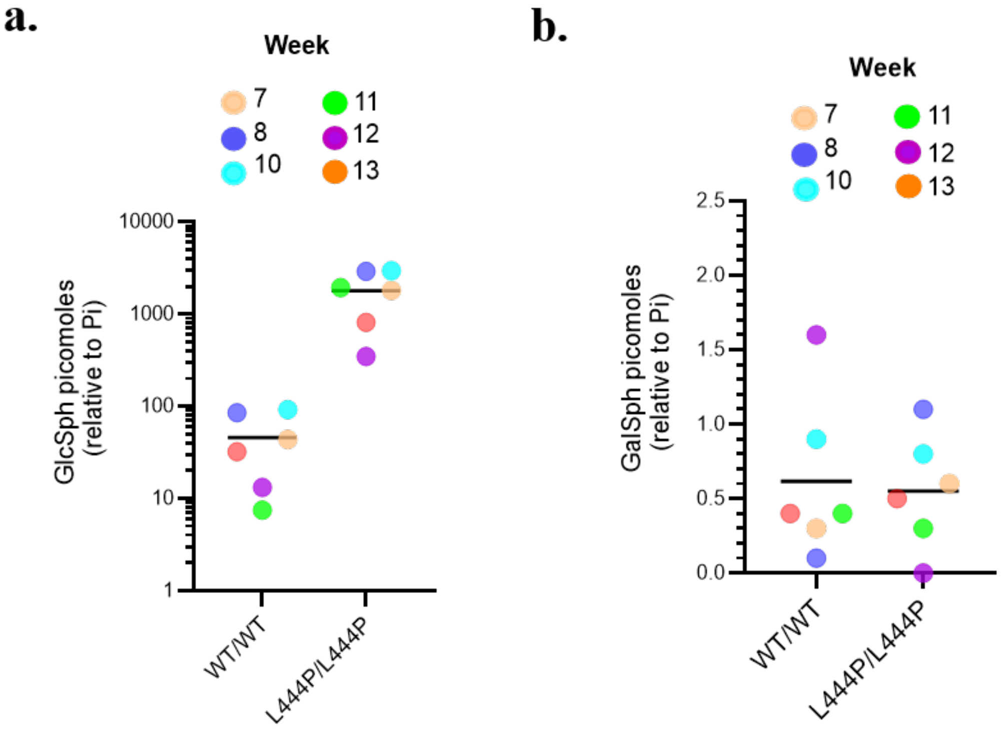



**Supplementary Figure 4: Accumulation of GlcSph in L444P, with low abundance of GalSph, for iPSC-derived macrophages harvested across weeks from an independently derived factory.** The levels of **(a)** GlcSph and **(b)** GalSph were measured from WT/WT and L444P/L444P macrophages, collected across weeks from factory #2. The isomers were separated by SFC and quantified by MS, using inorganic phosphate quantification to normalize input.

### Supplementary Figure 5

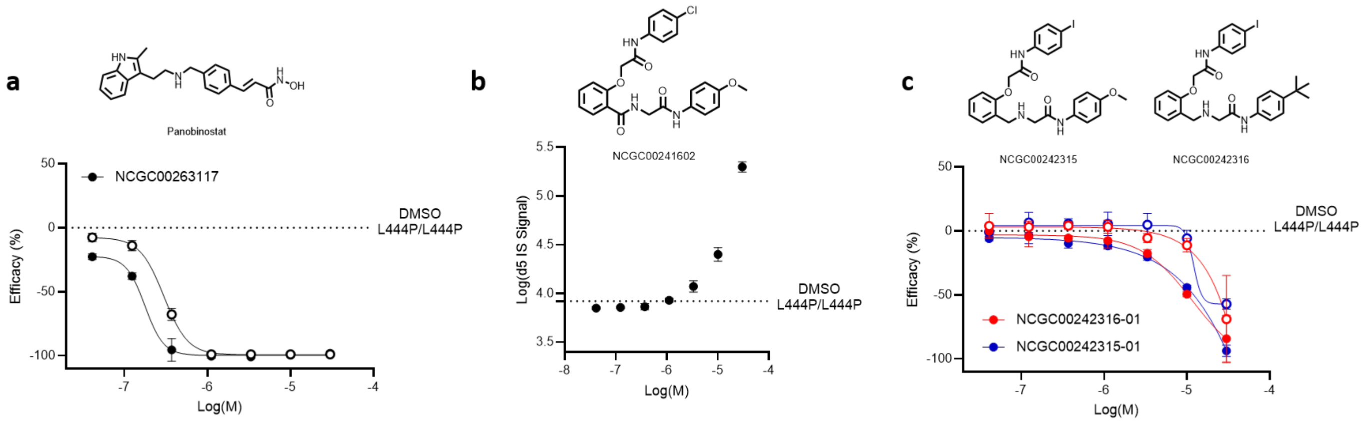



**Supplementary Figure 5: Identification of false-positives from the GlcSph assay.** **(a)** Dose-response curves for a control cytotoxic agent, panobinostat, shows strong toxicity that tracks with reduction of GlcSph. RFMS data shown as filled circles and CTG data shown as open circles (mean ± SD, n=3). **(b)** NCGC00241602, a 607 series analog, showed dose-dependent increase in the d5-GlcSph IS signal (mean ± SD, n=3). **(c)** Dose-response curves of two 607-series analogs with apparent cytotoxicity (mean ± SD, n=3). RFMS data show reduction in GlcSph (filled circles). CTG data show toxicity at top dose (open circles).

### Supplementary Figure 6

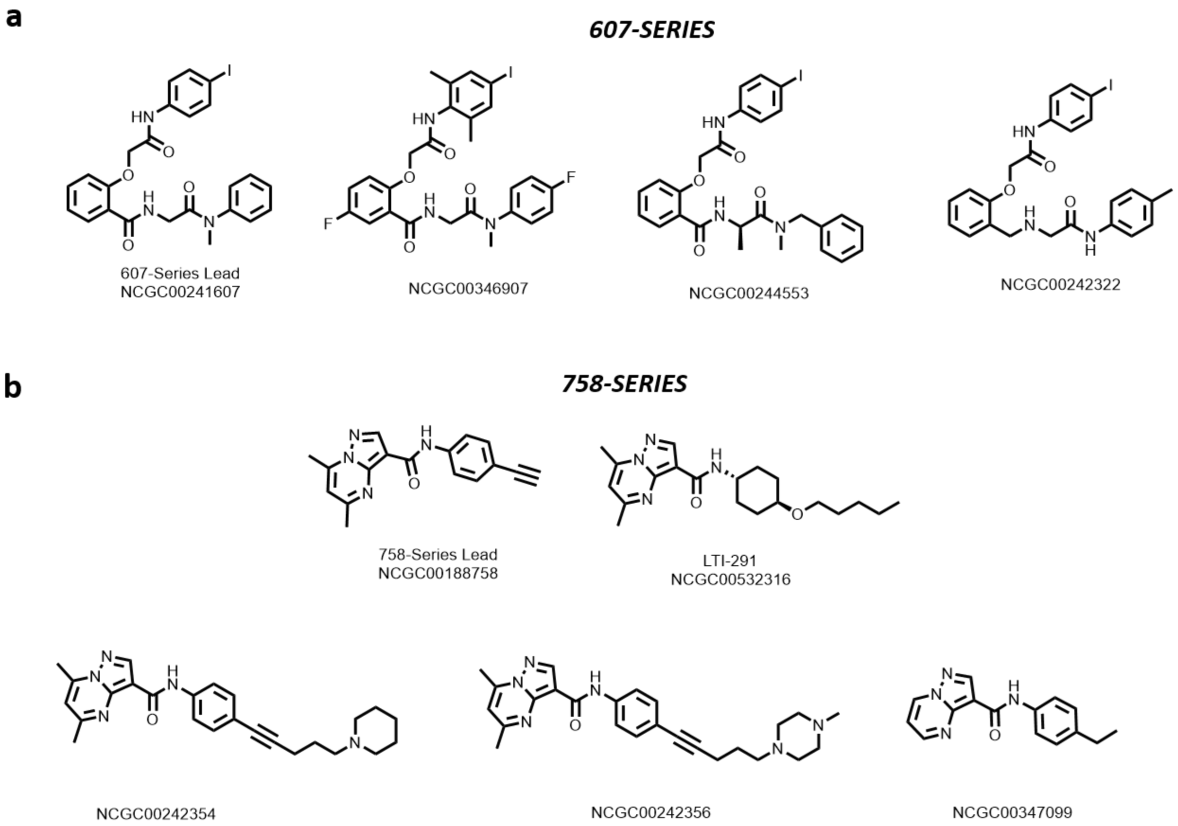



**Supplementary Figure 6**: **Small molecule structures.** Analogs within (a) 607- and (b) 758-series that exhibit greatest reduction in GlcSph in iPSC-derived macrophages, with dose-response data presented in Figure 7.
